# Age-related decline in gravity perception does not impair movement optimization

**DOI:** 10.64898/2026.12.02.770825

**Authors:** Robin Mathieu, Gabriel Poirier, Antoine Le Coguic, Patrick Manckoundia, France Mourey, Jérémie Gaveau

## Abstract

Successful movement in a gravitational environment relies on both sensory information about gravity and internal models that anticipate its effects on the body. Although aging affects multiple sensory systems involved in gravity perception, the impact of these changes on gravity-related motor control remains unclear. To address this question, we compared younger (n = 30; mean age = 23.6 years) and older (n = 30; mean age = 72.1 years) adults across a series of perceptual and motor tasks. Participants completed subjective visual, haptic, and postural assessments of spatial orientation, together with vertical arm movements, with and without vision, allowing us to quantify motor efficiency in the gravity environment. The results showed that older adults exhibited an overall decline in verticality perception, reflected by increased variability and bias in subjective visual vertical estimates and increased variability in postural judgments, and a tendency toward greater bias in haptic judgments. In contrast, their ability to optimize movement efficiency within the gravitational field, by minimizing muscle effort during arm movements, was preserved, even in the absence of vision. This dissociation suggests that accurate gravity perception may not be strictly required to exploit gravitational constraints during motor control. Consistent with this interpretation, no significant association was observed between perceptual performance and movement optimization. Together, these findings provide new insight into the dissociation between sensory decline and preserved motor function in aging, highlighting the robustness of anticipatory control in general and motor optimization processes in particular, despite degraded perception.

## Introduction

The ability to perceive the environment, particularly gravitational acceleration, is essential for maintaining postural stability and adapting movements to physical constraints. This perception relies on the integration of multisensory information, including visual, vestibular, and somatosensory cues (Barra et al., 2010; Dakin & Rosenberg, 2018), and is directly associated with fall risk in older adults (Horak, 2006; Menant et al., 2012; Totilienė et al., 2021). Aging is accompanied by declines in the accuracy of sensory information and its integration across multiple sensory systems (Saftari & Kwon, 2018; Swenor & Ehrlich, 2021; Zalewski, 2015), which may alter how older adults control their movements and maintain stability. However, how age-related sensory degradation affects the planning and optimization of movement remains poorly understood.

A large literature on age-related sensory alteration has examined the perception of verticality. To assess these abilities, several tests are commonly used, including the Subjective Visual Vertical (SVV), Subjective Haptic Vertical (SHV), and Subjective Postural Vertical (SPV) tests. These tasks require participants to align either themselves (SPV), a visually perceived segment (SVV), or a hand-held object (SHV) with their perception of vertical (Dakin & Rosenberg, 2018). Results from the SVV test, which requires aligning a tilted visual segment back to true vertical, generally show no significant age-related differences in average angular bias (Abdul Razzak et al., 2020; Baccini et al., 2014; Čakrt et al., 2016; Cheng et al., 2022; Fukata et al., 2017; Kobayashi et al., 2002; Zakaria et al., 2019). However, older adults display greater variability in their estimates (Baccini et al., 2014), especially when contextual cues disrupt perception (Abdul Razzak et al., 2020). For instance, performance on the Rod and Frame Test (RFT) — in which participants must align a rod to vertical while ignoring a tilted surrounding frame — tends to be more impaired in older adults, suggesting increased field dependence with age (Abdul Razzak et al., 2020; Abdul Razzak & Bagust, 2024; Adamski et al., 2026; Agathos et al., 2015; Eikema et al., 2013). Similarly, SVV estimations become less accurate under dynamic conditions, such as when participants must align a bar to vertical while disregarding surrounding moving visual stimuli, with older adults showing disproportionately larger errors compared to younger counterparts (Hayashi et al., 2024; Kobayashi et al., 2002; Totilienė et al., 2021). Although fewer studies have investigated haptic perception of verticality, available evidence indicates poorer performance in older individuals, implying that haptic assessments are sensitive to age-related decline (Čakrt et al., 2016; Silva et al., 2022). Similarly, postural vertical tests reveal age-related impairments, particularly when large deviations from upright are introduced (Fukata et al., 2017; Nestmann et al., 2020), further supporting the idea of declining environmental perception in older adults. Taken together, these findings suggest that age-related declines in verticality perception are most pronounced when visual information is absent, degraded, or misleading, pointing to an increased reliance on vision in older adults (Alberts et al., 2019; Barbanchon & Baudry, 2026; Eikema et al., 2012; Kobayashi et al., 2002).

Beyond its role in spatial orientation, the perception of gravity plays a role in motor control. Previous studies have shown that the motor system does not merely compensate for gravity, but actively exploits its mechanical effects to reduce muscular effort during arm movements (for a review, see White et al., 2020). Optimal control models that minimize muscular effort reproduce the main directional asymmetries observed during vertical arm movements, including an earlier peak velocity for upward than for downward movements (Berret et al., 2008; Crevecoeur et al., 2009; Gaveau et al., 2014, 2016, 2021). Electromyographic studies provide converging evidence, showing transient reductions, and sometimes negative phases, in phasic muscle activity during vertical movements, consistent with a contribution of gravity to movement production (Chambellant et al., 2024; Gaveau et al., 2021; Poirier et al., 2022). Together, these kinematic and muscular signatures indicate that gravitational forces are incorporated into movement planning to reduce the effort required to execute the movement. Notably, this optimization process appears sensitive to changes of gravitational sensory inputs, as experimentally altering graviceptive information has been shown to impact movement planning and optimization (Bringoux et al., 2012; Rousseau et al., 2016; Sciutti et al., 2012; Verdel et al., 2023). Given the age-related alterations in gravity perception described above, one might therefore expect a decline in gravity-related movement optimization with aging.

Only a limited number of studies have investigated how gravity-related motor planning and optimization change with healthy aging (Mathieu et al., 2026; Poirier et al., 2020; Poirier, Papaxanthis, Mathieu, et al., 2026; Wittenberg et al., 2022). Poirier et al. (2020) examined age-related changes in gravity-related motor planning during vertical arm movements and found that older adults, like younger adults, retained the characteristic directional kinematic asymmetries associated with effort minimization. These asymmetries were even slightly greater in older adults, a finding interpreted as possibly reflecting an altered estimate of gravitational effects or a stronger emphasis on effort minimization. Subsequent work incorporating electromyographic measures and both dominant and non-dominant arms confirmed that older adults remained able to exploit gravity efficiently, despite age-related changes in the lateralization of this process (Poirier, Papaxanthis, Mathieu, et al., 2026). Similar preservation of gravity-related motor optimization was reported by Mathieu et al. (2026). More broadly, effort minimization appears to remain an important determinant of motor behavior with aging, with older adults retaining the ability to reduce energetic costs and possibly assigning greater weight to effort when selecting movement strategies (Healy et al., 2023; Huang & Ahmed, 2014; Summerside et al., 2024). Preserved anticipatory control has also been reported outside the context of gravity-related optimization, with older adults maintaining effective feedforward planning when compensating for complex intersegmental dynamics (Matthijs et al., 2025). In contrast, Wittenberg et al. (2022) reported age-related alterations in accuracy, variability, coordination, and muscle co-contraction during unconstrained three-dimensional reaching against gravity. Together, these findings suggest that healthy aging affects several aspects of motor execution while leaving key anticipatory and effort-optimizing processes relatively preserved.

Taken together, these two research perspectives raise an apparent paradox: although some aspects of verticality perception decline with age, the ability to exploit gravitational effects during movement appears to remain largely preserved. Several mechanisms may explain this apparent dissociation between perception and action. Proprioceptive deficits have nevertheless been associated with altered motor function in both healthy and clinical populations (Riskowski et al., 2005; Tan et al., 2011), and aging may increase proprioceptive errors during limb movements (Tulimieri & Semrau, 2023). Yet, this perception–action relationship is far from systematic. Proprioceptive decline in healthy aging is often modest and task-dependent, and perceptual performance may be only weakly related to motor performance or sensorimotor adaptation (Kitchen & Miall, 2019; Saenen et al., 2023; Van De Plas & Orban de Xivry, 2026; Vandevoorde & Orban De Xivry, 2021). Moreover, the preservation of motor optimization despite sensory decline may reflect an age-related shift in the balance between sensory feedback and predictive control, with evidence for increased reliance on sensorimotor predictions and preserved anticipatory control despite less efficient feedback-dependent corrections (Matthijs et al., 2025; Parthasharathy et al., 2022; Poirier et al., 2020; Poirier, Papaxanthis, Mathieu, et al., 2026; Wolpe et al., 2016). Another possible explanation is that older adults rely more on visual information to compensate for age-related declines in other sensory modalities (Alberts et al., 2019; Eikema et al., 2012). Performing movements without visual information may therefore reveal age-related impairments in motor optimization.

The present study therefore examined, within the same young and older participants, whether individual differences in verticality perception are associated with gravity-related motor optimization. Participants performed perceptual assessments of verticality together with vertical arm movements performed with and without vision. Because gravity-related motor optimization relies strongly on anticipatory control, and predictive motor mechanisms appear relatively preserved in healthy aging, we hypothesized that perceptual performance would be only weakly associated with motor optimization. We further predicted that, if older adults rely more strongly on visual information, removing vision would disproportionately reduce gravity-related motor optimization in this group.

## Methods

### Participants

Sample size was determined by feasibility: we recruited as many participants as possible over a predefined recruitment period. The final sample comprised thirty younger adults (23.6 ± 3.4 y.o.) and thirty older adults (72.1 ± 5.6 y.o.). Sensitivity analyses based on the achieved sample size are reported in the Statistical section

Participants had normal or corrected-to-normal vision and reported no neurological, musculoskeletal, sensory, or cognitive disorders that could affect motor or sensory function. None had sustained an upper-limb fracture nor any surgery of the right upper limb within the year preceding the study, and none reported upper-limb pain or disorders that could affect arm movements. All older participants were community-dwelling adults living independently. The laterality index of each participant was greater to 50 (Edinburgh Handedness Inventory, Oldfield, 1971), indicating that all participants were right-handed. The study was carried out following legal requirements and international norms (Declaration of Helsinki, World Medical Association, 1964) and approved by the French National Ethics Committee (2019-A01558-49).

### Experimental Protocol

All participants performed the tasks in a randomized order. Two types of tasks were used: perceptual tasks and arm pointing movements.

#### ARM task

This task resembled those used in several previous studies investigating human movement adaptation to gravity (Gaveau et al., 2014, 2016, 2021; Gaveau & Papaxanthis, 2011; Gentili et al., 2007; Hondzinski et al., 2016; Le Seac’h & McIntyre, 2007; Mathieu et al., 2026; Poirier et al., 2020, 2022; Poirier, Papaxanthis, Mathieu, et al., 2026; Yamamoto & Kushiro, 2014). These studies showed that participants take advantage of gravity effects in reducing muscle effort during such task. In the present study, participants used their right arm to perform single-degree-of-freedom vertical flexion/extension movements around the shoulder joint (Figure 1A). They completed two blocks of arm movements in a randomized order: one block of thirty movements with vision and another of thirty movements in complete darkness. Two targets, small red LEDs, were positioned in front of the participant’s right shoulder in a parasagittal plane, at a distance equal to 90cm. The LEDs were positioned behind a black sheet to remove visual vertical reference cues during blocks in the dark. The movement amplitude between the targets was 45°, with the upward target at 112.5° (the arm being oriented 22.5° above horizontal) and the downward target at 67.5° (22.5° below horizontal) shoulder flexion/extension. The trial organization was consistent across blocks and proceeded as follows: i) the experimenter signaled the participant to get ready; ii) the participant adopted the initial position; iii) after a brief delay of approximately 1 second, the experimenter verbally indicated that the participant could reach the final position at their discretion (reaction time was not emphasized); iv) the participant held the final position for about 1 second; v) the experimenter instructed the participant to return to the starting position whenever they wished; vi) the participant held the final position for about 1 second; vii) the participant relaxed. In the dark, the two LEDs were never lit simultaneously, to avoid creating a vertical cue, whereas in the vision block, they remained constantly on.

**Figure 1.**
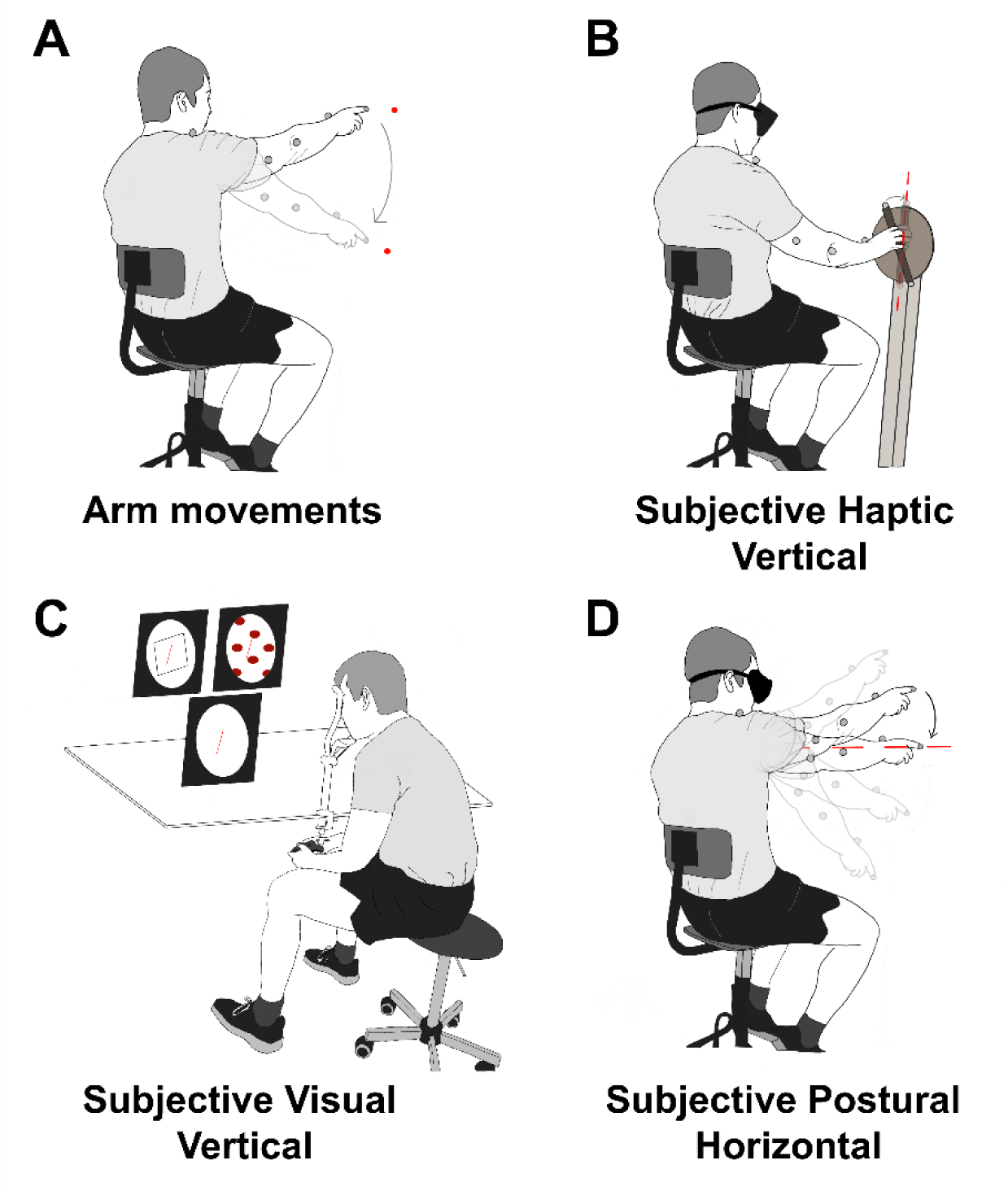
Illustration of the four tasks. Each panel illustrates one of the tasks. A: Single degree of freedom arm movements flexion/extension around the shoulder joint. Participants performed upward and downward arm movements between two targets, the room being either illuminated or dark. B: Subjective Haptic Vertical. Participants had to bring a rod to a vertical orientation from different initial angular positions. C: Subjective Visual Vertical. Participants had to bring a virtual line to a vertical orientation from different initial angular positions. Three different visual contexts were used: none (lower), static with a tilted squared frame (upper left), and dynamic with spheres rotating (upper right). D: Subjective Postural Horizontal. Participants were blindfolded and had to place their arm in a horizontal orientation, from different initial angular positions.

To prevent muscle fatigue, a short rest period of approximately 15 seconds separated the trials, and participants could rest as long as needed between blocks. Before each block, participants were allowed to perform about three practice trials. The instruction was to perform all the movements slightly above natural speed.

#### Subjective Haptic Vertical task

This task has already been used in several studies (Bronstein et al., 2003; Čakrt et al., 2016; Day et al., 2022). The experimental setup for measuring subjective haptic vertical (SHV), displayed on Figure 1B, consisted of a vertical round board with a wooden rod, 20 cm long and 2 cm thick, mounted at its center. The rod could rotate 360° around its central axis, requiring only minimal force to change its orientation. The rod was positioned approximately 40 cm in front of the participant and aligned with their right elbow. During the tests, subjects sat in a chair while blindfolded and reached for the rod in the most comfortable manner. Ten trials were performed, five counterclockwise and five clockwise (starting positions: approximately 15°, −15°, 30°, −30°, 45°, −45°, 60°, −60°, 80°, −80°). The tests were organized as follows: i) the experimenter placed the rod in an oblique position; ii) the participant was instructed to return the rod to a vertical position; iii) the participant could release the rod once they were satisfied with its position and relaxed. The instruction was to perform the task precisely without any timing constraint. Participants were allowed to perform a few practice tests before the block.

#### Subjective Visual Vertical task

This task has already been largely used in the clinical and research fields (Abdul Razzak et al., 2020; Čakrt et al., 2016; Cheng et al., 2022; Dakin & Rosenberg, 2018; Fukata et al., 2017; Khattab et al., 2012; Kobayashi et al., 2002; Zakaria et al., 2019). The experimental setup for measuring subjective visual vertical (SVV), displayed on Figure 1C, consisted of a computer screen on which a round mask (30cm diameter) was fixed. Once the participant was positioned at 60cm from the screen using a chin and forehead support, no visual cues other than what was displayed on the screen were visible. The software Virtualys, commonly used in clinical settings, was used. Participants were asked to use a controller to bring a virtual bar to a perfectly upright orientation. They performed three randomized blocks: i) standard SVV without anything else on the screen; ii) SVV with a static tilted (13° to the left) squared frame (also known as Rod and Frame Task), 14.5cm side, as the visual background; iii) SVV with a dynamic background made up of round white shapes on a black background, 2 cm in diameter, rotating at 24 degrees per second, with the direction of rotation automatically varied across trials by the software. Participants performed 24 randomized trials per block, with initial rod angles of 1°, 2°, 4°, 8°, 16°, 32°, and their corresponding negative counterparts, each repeated twice. Participants had as much time as they needed to complete the task.

#### Subjective Postural Horizontal task

Participants performed another perceptual task, displayed on Figure 1D. The aim was to include a postural task that was closely related to the arm movement task we study here. Participants were tasked to return their arm to a horizontal position after their arm was passively moved obliquely by the experimenter. During the tests, subjects sat in a chair with their eyes blindfolded. Ten trials were performed, five counterclockwise and 5 clockwise (approximately 8°, −8°, 15°, −15°, 22°, −22°, 30°, −30°, 45°, −45° around horizontal). Trials were organized as follows: i) the experimenter placed the arm of the participant in an oblique position; ii) the participant was instructed to move their arm to a horizontal position; iii) the participant stayed in the position for about one second; iv) the participant was instructed to move back to the start position; v) the participant stayed in the position for about one second; vi) the participant could relax their arm. The instruction was to perform the task as precisely as possible without any timing constraint. Participants were allowed to perform a few practice trials before the block.

### Data Collection

#### Kinematics

We placed five reflective markers on the participant’s body at the following locations: the shoulder (acromion), the arm (middle of the humerus), the elbow (lateral epicondyle), the wrist (ulnar styloid process), and the finger (nail of the index finger). We also placed two markers at both ends of the stick of the SHV apparatus. We recorded the position of all markers with an optoelectronic motion capture system (Vicon system, Oxford Metrics, UK; 5 cameras) at a sampling frequency of 100 Hz. The spatial variable error of the system was less than 0.5mm.

#### EMG

After shaving and cleaning the skin, we placed two bipolar surface electrodes (Cometa, pico EMG, sampling frequency: 1000Hz) on the anterior (AD) and posterior (PD) heads of the deltoid of the participants’ right shoulder. The location of each electrode was determined following the recommendations from Barbero et al. (2012). The Giganet unit (Vicon, Oxford Metrics, UK) synchronously recorded kinematic and EMG data.

### Data Analysis

We processed kinematic and EMG data using custom programs written in Matlab (Mathworks, Natick, MA). Data processing was similar to previous studies (Gaveau et al., 2021; Mathieu et al., 2026; Poirier et al., 2022) and similar for all tasks.

#### Kinematic analysis - arm movement task

First, we filtered marker positions using a third-order low-pass Butterworth filter (5 Hz cut-off, zerophase distortion, “butter” and “filtfilt” functions). A 10% threshold of the peak velocity (3D) of the finger was used to define movement onset and offset. The following parameters were computed to quantify kinematic patterns (see Figure 2A, 2B): i) movement duration (MD = offset - onset); ii) movement amplitude (Amp = offset angle - onset angle); iii) relative duration to peak velocity (rD-PV = duration to peak velocity / MD). The rD-PV parameter has been classically used in the literature to test motor optimation in the gravity environment (Gaveau et al., 2016; Gaveau & Papaxanthis, 2011; Gentili et al., 2007).

**Figure 2.**
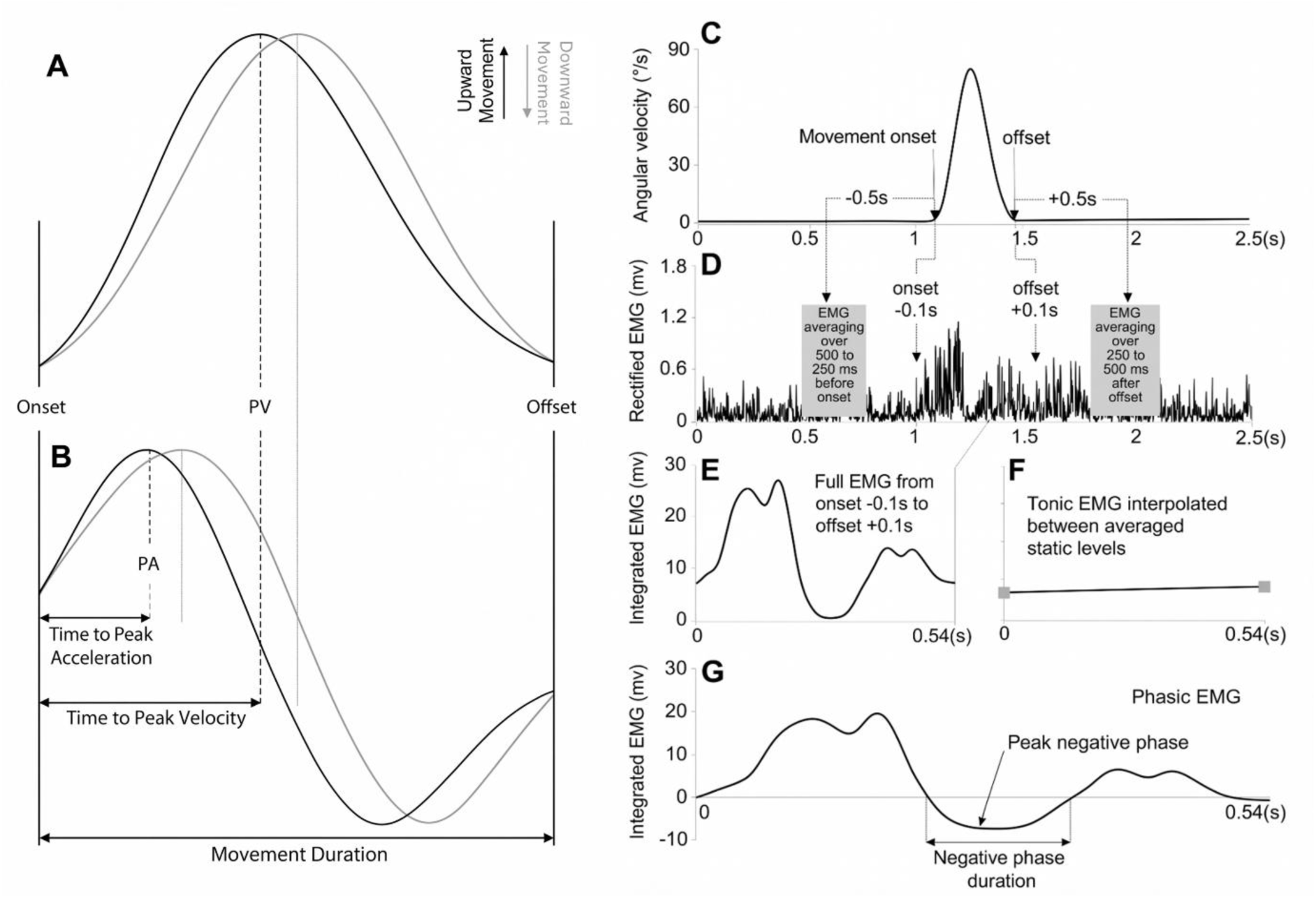
Kinematic and electromyographic analyses of arm movements. A–B. Schematic velocity (A) and acceleration (B) profiles for upward (black) and downward (gray) arm movements, showing the temporal directional asymmetries. PV and PA stand for peak velocity and peak acceleration, respectively. The relative duration to peak velocity (RDPV) is calculated as the time to peak velocity divided by movement duration. C–G. Illustration of the procedure used to extract the phasic EMG component and quantify negativity. C. Velocity profile showing movement onset and offset. D. Rectified EMG signal and identification of the static phases before and after movement. E. Processed EMG signal around movement execution. F. Tonic EMG component estimated by interpolating between the mean EMG activity of the two static phases. G. Phasic EMG component obtained by subtracting the tonic component from the full EMG signal, illustrating the duration and peak amplitude of the negative phase. The Negativity Index is computed as the ratio of the negative phasic area to the corresponding tonic area, multiplied by the relative duration of the negative phase.

#### EMG analysis - arm movement task

##### Pre-processing

AD EMG signals were rectified and filtered using a bandpass third-order Butterworth filter (30-300 Hz, zero-phase distortion) followed by a low-pass filter (5 Hz) to highlight key muscular activity features. Signals were integrated using a 50ms sliding window (trapezoidal integration in Matlab), and then cut off.

##### Phasic/Tonic Separation

The phasic component of each EMG signal was extracted using a subtraction method (Buneo et al., 1994; d’Avella et al., 2006, 2008; Flanders et al., 1994; Flanders & Herrmann, 1992; Gaveau et al., 2021, see Figure 2C-G). The tonic component was estimated by interpolating between the mean EMG activity recorded 500 to 250 ms before movement onset and 250 to 500 ms after movement offset. The phasic component was then obtained by subtracting the estimated tonic component from the processed EMG signal. This analysis quantifies how the central nervous system exploits gravitational torque during movement.

##### Quantifying Negativity

Negative epochs were defined as intervals where the phasic EMG signal fell below zero minus three times the standard deviation of a stable phase recorded between 500 and 250 ms before movement onset. For a negative phase to be detected, the activity had to remain below this threshold for at least 50ms. This threshold was set to avoid false positives and remained consistent across analyses. We computed the Negativity Index: defined as T x |NA| / TA, with NA the Negative Area integrated on the phasic signal between negativity onset and offset, TA the Tonic Area integrated on the tonic signal between the negativity onset and offset, and T the duration of the negative epoch normalized by movement duration. This value is always positive or null. The higher the value, the greater the efficiency.

#### Subjective Vertical analysis

##### SVV

For each acquisition, the Virtualys software provided the signed angular value corresponding to the angle between the actual vertical and the rod. For each participant and condition, perceptual bias was quantified as the absolute value of the mean signed angular error across trials. Perceptual variability was quantified as the standard deviation of the signed angular errors across trials.

##### SHV

We first filtered the top and bottom markers on the rod using a third-order low-pass Butterworth filter (5 Hz cut-off, zero-phase distortion, butter and filtfilt functions). For each trial, we calculated the mean position of each marker over a 20-sample window at the end of the recording. We then computed the vector connecting the top and bottom markers and calculated its angle relative to the vertical ([0,0,1] in the laboratory coordinate system) using the dot product in three-dimensional space, without projection onto a specific plane. For each participant, perceptual error and variability were quantified as the mean and standard deviation of these unsigned angular errors, respectively.

##### SPH

We first filtered the shoulder, elbow, and finger markers using a third-order low-pass Butterworth filter (5 Hz cut-off, zero-phase distortion, butter and filtfilt functions). For each trial, we calculated the mean position of each marker over a 20-sample window at the end of the recording during a steady phase. We then computed the vector from the elbow to the finger and calculated its angle relative to the horizontal ([0,-1,0] in the laboratory coordinate system) using the dot product without projection onto a specific plane. For each participant, perceptual error and variability were quantified as the mean and standard deviation of these unsigned angular errors, respectively.

### Missing data

One younger adult and one older adult could not complete the arm movement task in darkness due to discomfort. One older adult could not perform any of the SVV tasks, while one younger and one older adult could not complete the dynamic SVV condition because they felt unwell. Due to poor motion capture tracking, fewer than six trials were usable for three participants in the haptic task (one younger and two older adults) and two participants in the postural task (two younger adults). Their data were therefore excluded from the respective analyses.

### Statistics

We performed repeated measures analyses of variance (ANOVA) using JASP software, to compare Groups and conditions on the perceptive and motor tests. For the subjective visual vertical tests, we used a mixed ANOVA with a between-subjects factor Age (two levels: Young/Older) and a within-subjects factor Field (three levels: Standard, Static, and Dynamic). For arm pointing movements, we used a mixed ANOVA with a between-subjects factor Age (two levels: Young/Older), a within-subjects factor Illumination (two levels: Light or Dark), and another within-subjects factor Direction (two levels: Upward or Downward). Because our analyses revealed some non-significant age effects, we additionally performed Bayesian equivalence tests (equivalence bounds: Cohen’s *d* = ±0.20) to determine whether the absence of statistical significance could be interpreted as evidence that young and older adults exhibited equivalent movement performance. We performed independent samples t-tests for the postural and haptic tasks.

Finally, to address the main question of this study—’Is a decline in perceptual ability associated with a decline in motor optimization ability?’—we used linear mixed-effects models to examine whether perceptual measures predicted ΔRDPV, EMG negativity, and movement duration. To distinguish between visual and body-related perceptual abilities, we computed four perceptual indices: visual bias and variability (SD) derived from the subjective visual vertical (SVV) tests, and body-related bias and variability (SD) derived from the subjective haptic vertical and subjective postural horizontal tasks. Each index was computed by normalizing and averaging the corresponding measures across tasks or conditions.

Separate models were fitted for each combination of motor outcome (ΔRDPV, Negativity Index, and movement duration) and perceptual index (visual bias, visual variability, body-related bias, and body-related variability), resulting in 12 models. For each participant and illumination condition, the Negativity Index and movement duration were averaged across upward and downward movements. ΔRDPV was computed by subtracting the RDPV of upward movements from the RDPV of downward movements. Each model included age group, illumination condition (light or dark), and one perceptual index as fixed effects. Participant was included as a random intercept to account for repeated measurements across the light and dark conditions. The significance of fixed effects was assessed using t-tests with Satterthwaite’s approximation for degrees of freedom. Holm–Bonferroni corrections were applied separately to the 12 tests associated with each family of predictors (age group, illumination condition, and perceptual indices).

Because sample size was determined by feasibility rather than by an a priori power calculation, we performed sensitivity analyses to characterize the magnitude of effects that could be reliably detected with the achieved sample. With 30 participants per age group, two-sided between-group comparisons had 80% power at α = .05 to detect standardized mean differences of approximately Cohen’s d ≥ 0.74. Across the full sample of 60 participants, associations of approximately |r| ≥ 0.35 could be detected with 80% power. For repeated-measures ANOVAs and linear mixed-effects models, statistical sensitivity additionally depends on the correlation and covariance structure of repeated observations; therefore, no single minimum detectable effect size was assigned to these analyses.

## Results

### Arm movement task

#### Movements duration

Movement speed was not influenced by the presence or absence of light or by age group (see Figure 3). Indeed, our analysis did not reveal any Age or Illumination Conditions impact on movement duration (Age: F_(1,56)_=1.90, P=1.74E-01, ƞ^2^=0.033, Illumination Conditions: F_(1,56)_=0.00, P=9.39E-01, ƞ^2^=0.000 and interaction Age x Illumination Conditions effect: F_(1,56)_=0.36, P=5.52E-01, ƞ^2^=0.006).

**Figure 3.**
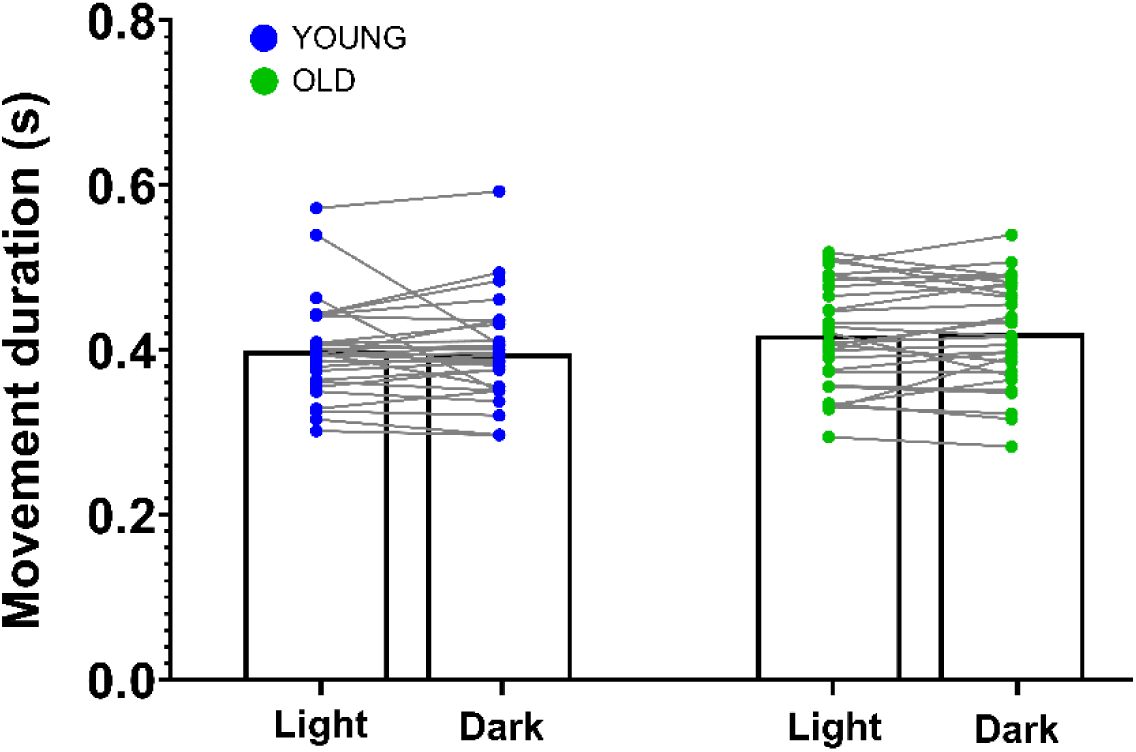
Mean movement durations (s) for arm movements performed in both conditions (with light and in darkness) and for both groups. The bars represent the group means. Each point corresponds to the average duration of the trials of one participant averaging both upward and downward movements. Each line connects the durations of the same participant in both illumination conditions. The blue points represent the young participants, and the green points correspond to the older participants.

#### Markers of motor optimization

Two classically studied optimization markers have been computed: the relative duration to peak velocity (RDPV) and the negativity index (see Figure 4). Both markers were strongly linked to direction (RDPV: F_(1,56)_=41.6, <u>P=2.88E-08</u>, ƞ^2^=0.426, negativity index: F_(1,56)_=212.7, <u>P=2.25E-20</u>, ƞ^2^=0.798). The relative duration to peak velocity was shorter for upward movements compared to downward movements. Similarly, we observed more negativity for downward movements than upward movements. However, the Illumination and age factors had no impact on motor optimization, as testified by the absence of a significant effect on RDPV (Age : F_(1,56)_=1.74, P=1.92E-01, ƞ^2^=0.030, Illumination Conditions: F_(1,56)_=0.149, P=7.01E-01, ƞ^2^=0.003, interaction Age x Illumination Conditions effect: F_(1,56)_=0.490, P=4.87E-01, ƞ^2^=0.009, and interaction Age x Illumination Conditions x Directions effect: F_(1,56)_=0.763, P=3.86E-01, ƞ^2^=0.013) and negativity index (Age : F_(1,56)_=0.203, P=6.54E-01, ƞ^2^=0.004, Illumination Conditions: F_(1,56)_=0.443, P=5.09E-01, ƞ^2^=0.008 and interaction Age x Illumination Conditions effect: F_(1,56)_=3.17, P=8.03E-02, ƞ^2^=0.056). To determine whether these non-significant age effects reflected a true absence of meaningful differences, Bayesian equivalence tests were conducted using an equivalence interval of Cohen’s *d* = ±0.20. These analyses provided moderate evidence for practical equivalence between young and older adults for ΔRDPV in both the Illumination (BF = 4.14) and dark (BF = 7.09) conditions. For the negativity index, moderate evidence for equivalence was found for upward movements in the dark (BF = 6.57) and downward movements in the dark (BF = 6.86), as well as for upward movements in the Illumination (BF = 3.56). Evidence for equivalence was weaker for downward movements in the Illumination (BF = 1.80), providing only anecdotal support for practical equivalence. Overall, these Bayesian analyses support the conclusion that motor optimization was preserved with aging although the strength of evidence varied across conditions.

**Figure 4.**
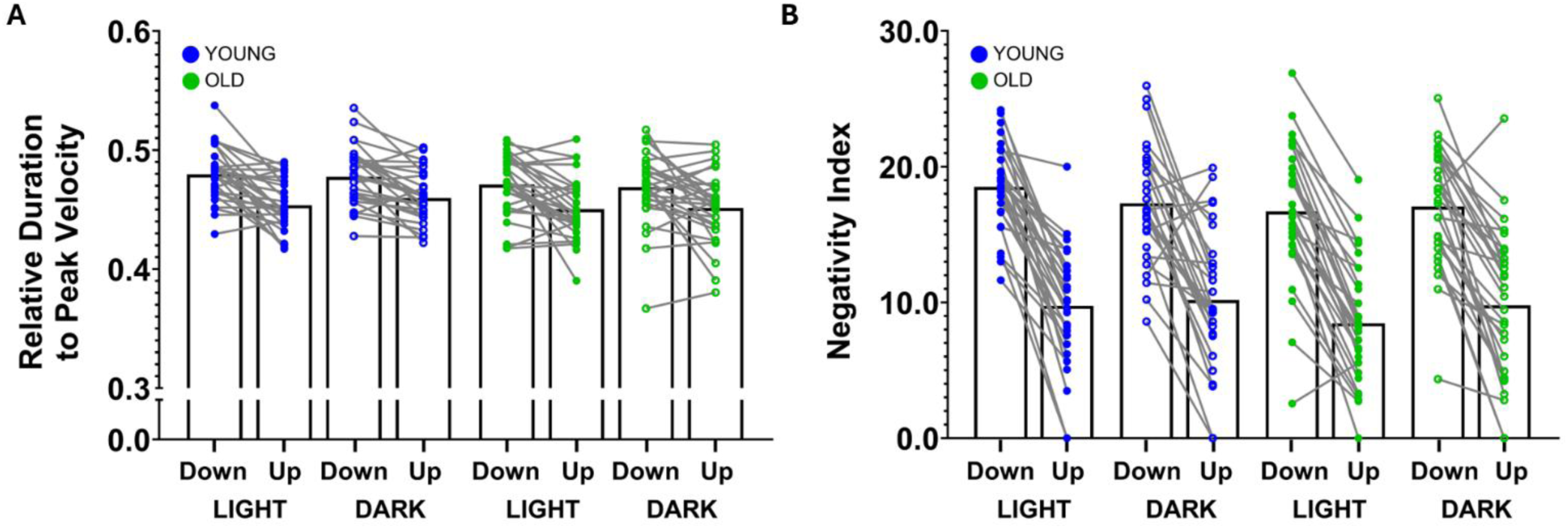
Optimization markers for arm movements performed in both conditions (with light and in darkness), both directions (upward and downward) and for both groups. A. Relative Duration to Peak Velocity. B. Negativity Index computed on the anterior deltoid. Each bar represents the group means. Each point corresponds to the average of the trials of one participant. Each line connects the metrics of the same participant in both directions. The blue points represent the young participants, and the green points correspond to the older participants. The filled points represent the downward movements, while hollow circles represent the upward movements.

### Perceptual tasks

#### Subjective Visual Vertical

We used the absolute value of the mean signed angular error (perceptual bias) and the standard deviation of signed angular errors (perceptual variability) to quantify the participants’ ability to perceive verticality during the visual task (see Figure 5). We used 3 visual context conditions (standard, static context and dynamic context, see methods). Both criteria were strongly linked to context conditions (mean bias: F_(2,110)_=50.8, <u>P=1.64E-10</u>, ƞ^2^=0.336, SD: F_(2,110)_=18.0, <u>P=1.75E-07</u>, ƞ^2^=0.246). Furthermore, age significantly influenced the subjective Visual Vertical. Indeed, our analysis revealed an Age (F_(1,55)_=26.6, P=3.60E-06, ƞ^2=0.326) and an Age x Context Conditions impact on the mean bias (F_(2,110)_=22.3, P=7.40E-09, ƞ^2=0.289) and on the **SD** (Age : F_(1,55)_=27.8, <u>P=2.37E-06</u>, ƞ^2^=0.335, and interaction Age x Context Conditions effect: F_(2,110)_=8.17, <u>P=4.92E-04</u>, ƞ^2^=0.129). The average bias and the variability were greater for older adults. The introduction of context, whether static or dynamic, had a greater impact on the older than on younger adults. The static context predominantly increased bias, whereas dynamic context primarily increased variability in older adults, indicating that the two contexts affected different aspects of verticality perception.

**Figure 5.**
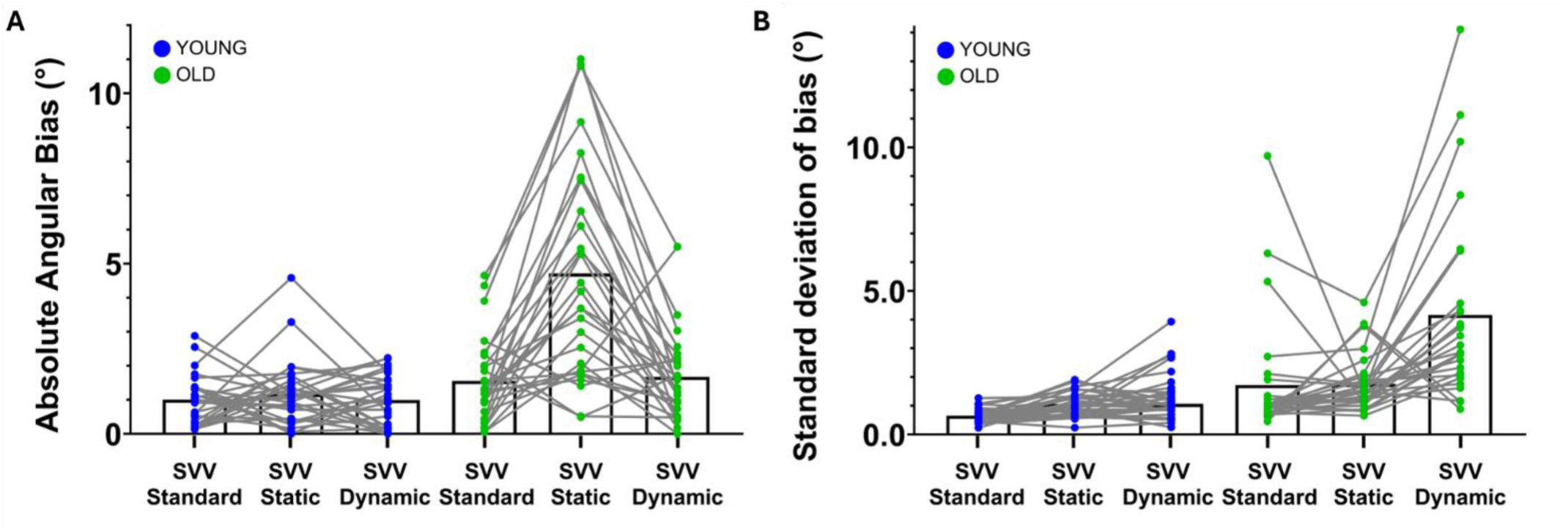
Subjective visual vertical estimated bias and variability for three contexts (none, static tilted square, and dynamic). A. Absolute mean angular bias. B. Standard deviation of the bias. Each bar represents the group means. Each point corresponds to the average value or the standard deviation over the trials of one participant. Each line connects the metrics of the same participant in the different conditions. The blue points represent the young participants, and the green points correspond to the older participants.

#### Subjective Haptic & Postural Horizontal

Similarly to SVV, we used the mean bias and standard deviation to quantify the Age differences. Figure 6 illustrates the results. Age-related differences emerged in the arm postural tests, with older adults showing greater variability (Bias: t_(56)_=-0.763, P=4.48E-01, Cohen’s d=-0.201; SD: t_(56)_=4.92, <u>P=7.84E-06</u>, Cohen’s d=1.294). Haptic tests also showed a tendency toward an age effect, with a bias moderately larger in older adults (Bias: t_(55)_=1.999, P=5.06E-02, Cohen’s d=0.530; SD: t_(55)_=1.176, P=2.45E-01, Cohen’s d=0.311).

**Figure 6.**
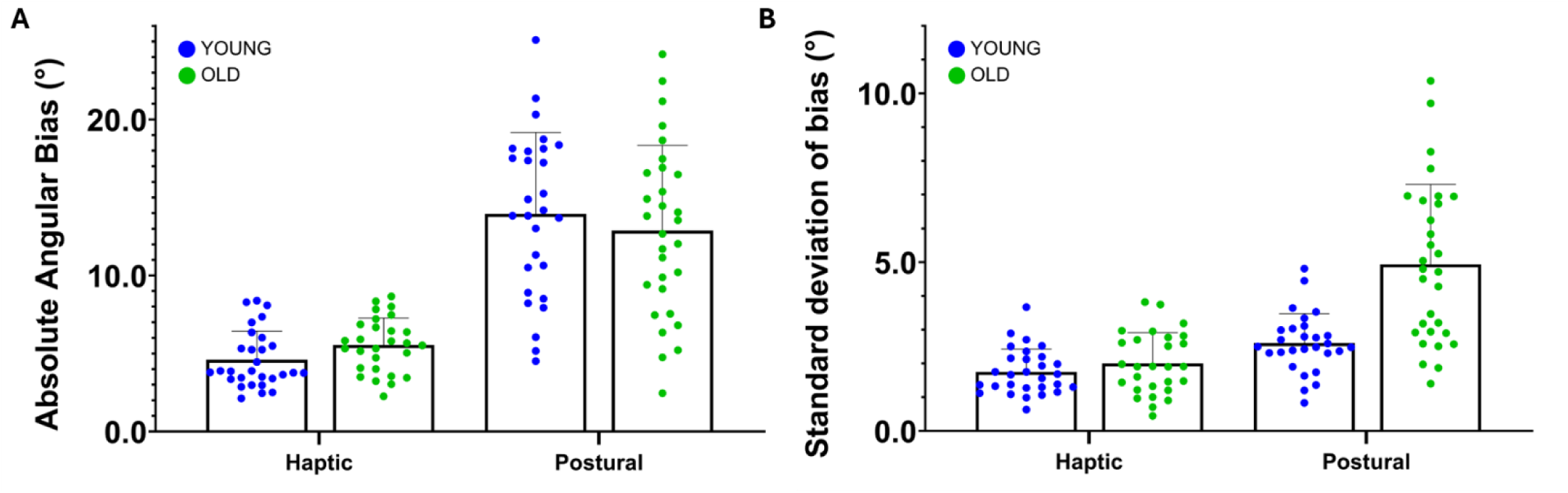
Subjective haptic vertical and postural horizontal estimated bias and variability. A. Absolute mean angular bias. B. Standard deviation of the bias. Each bar represents the group means, and the error bars are the standard deviations. Each point corresponds to the average value or the standard deviation over the trials of one participant. The blue points represent the young participants, and the green points correspond to the older participants.

### Link between optimization & perception

Figure 7 and Supplementary Table 1 summarize the results of the 12 linear mixed-effects models examining the associations between visual and body-related perceptual indices and the three motor outcomes (ΔRDPV, Negativity Index, and movement duration).

**Figure 7.**
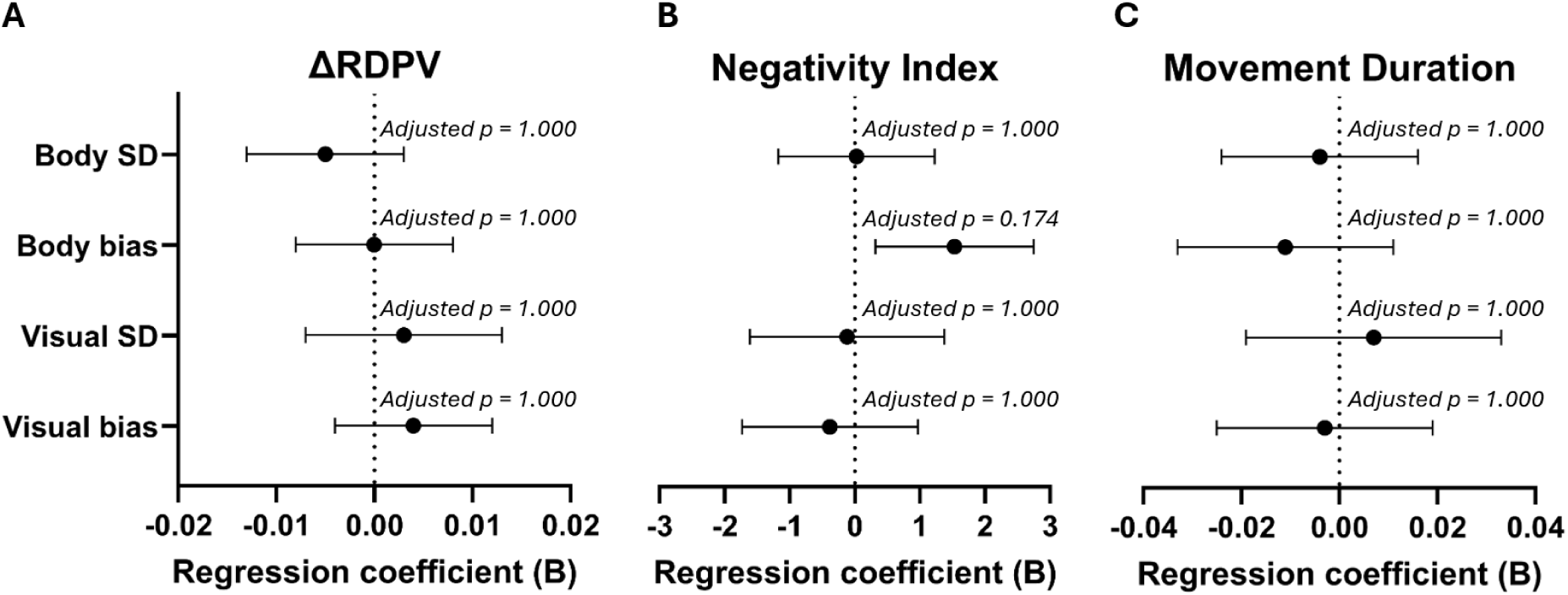
Associations between gravity perception and movement optimization. Unstandardized regression coefficients (B) and their unadjusted 95% confidence intervals obtained from linear mixed-effects models examining the relationships between visual and body-related perceptual indices and (A) ΔRDPV, (B) Negativity Index, and (C) Movement Duration. Each model included age group and illumination condition as fixed effects and participant as a random intercept. None of the perceptual predictors remained significant following Holm–Bonferroni correction (see adjusted p values).

Neither ΔRDPV nor movement duration was significantly associated with any perceptual index (all adjusted p > 0.05). For EMG negativity, body-related perceptual bias was positively associated with the Negativity Index before correction for multiple comparisons (B = 1.532, 95% CI [0.316, 2.749], uncorrected <u>p = 0.014</u>). However, this association was no longer significant following Holm–Bonferroni correction (adjusted p = 0.174). None of the other perceptual indices significantly predicted EMG negativity.

Neither age group nor illumination condition significantly influenced any of the motor outcomes after correction for multiple comparisons.

## Discussion

The present study investigated how aging affects the perception of gravity, the optimization of arm movements in the gravity field, and the relationship between these perceptual and motor processes. Through a series of perceptual and motor tasks involving younger and older adults, our results reveal that while older adults show a significant decline in gravity perception (e.g., in visual, haptic, and postural vertical tasks), their ability to optimize movement within the gravitational field remains intact.

### Motor control results are in line with those of previous studies

The findings corroborate previous research on arm movements, which proposed that motor control leverages gravity to conserve energy (Berret et al., 2008; Crevecoeur et al., 2009; Gaveau et al., 2014, 2016, 2021; Gaveau & Papaxanthis, 2011). In this study, we examined both (i) the temporal organization of movement, specifically the delta of the relative duration to peak velocity, and (ii) muscle activation, focusing on the magnitude of negative phases in phasic EMG patterns. Both markers are considered markers of gravity-related energy efficiency. Prior experimental and modeling work demonstrated that these parameters stem from an optimal control process that orchestrates efficient arm movements within the gravitational field (Gaveau et al., 2014, 2016, 2021). Consistent with previous recent results (Mathieu et al., 2026; Poirier et al., 2020; Poirier, Papaxanthis, Mathieu, et al., 2026), we observed similar temporal organization of movements in both older and younger adults. Indeed we found a similar magnitude of negativity in phasic EMG patterns between younger and older participants. In simple terms, the central nervous system organizes kinematic and electromyographic patterns that exploit gravity to assist movement production—contributing to acceleration during downward movements and to deceleration during upward movements—thereby reducing muscular effort. Older adults appear to preserve this ability to produce energy-efficient movements in the gravitational field.

### Perception results are in general accordance with the Literature

Our findings for the subjective visual vertical (SVV) task align with expectations. Previous studies have shown that the standard SVV test does not distinguish between younger and older adults (Abdul Razzak et al., 2020; Čakrt et al., 2016; Fukata et al., 2017; Kobayashi et al., 2002), although more complex tests may do so. For instance, Kobayashi et al. (2002) introduced a dynamic context during the SVV test and observed a stronger impact on older adults compared to younger participants. Similarly, we found a significant Age x Condition interaction, with older adults exhibiting greater bias and variability as the visual context changed.

In the haptic task, older adults tended to exhibit greater bias, although this difference did not reach statistical significance. This finding is consistent with Čakrt et al. (2016) and Silva et al. (2022), who also reported age-related degradation in haptic vertical perception. However, unlike Silva et al. (2022), we did not observe greater variability in older adults on this task, suggesting that aging may primarily affect accuracy rather than consistency under our experimental conditions. Furthermore, Čakrt et al. (2016) reported that differences in mean bias were mainly observed when older adults grasped the rod in a supinated hand posture. In the present study, we did not specifically manipulate or analyze hand orientation, which may partly explain differences between our results and those previously reported.

Finally, the postural test revealed an age-related difference with older adults being more variable. Our test is not directly comparable to those in the literature since it has not been previously used. However, studies investigating subjective postural vertical have reported age-related impacts. Their paradigms involved tilting the entire body and then asking participants to return to an upright position (Fukata et al., 2017; Nestmann et al., 2020). In contrast, we asked participants to return their arm to a horizontal position after being tilted, aiming for a task closer to the motor task investigated here. In our case, older adults exhibited greater variability without a significant increase in bias. These results may be in line with recent evidence suggesting that age-related proprioceptive decline is smaller and less systematic than traditionally assumed. Indeed, Van de Plas and Orban de Xivry (2026) showed that age-related changes in upper-limb proprioception are generally limited in magnitude and depend on the task. Their results indicate that older adults can perform similarly to younger adults in several proprioceptive tasks. Within this context, the preserved mean performance observed in our arm-based postural task, alongside increased variability, may reflect only subtle changes in proprioception.

### Age-related visual dependence does not affect motor optimization

Humans dynamically adjust the relative weighting of sensory inputs according to availability and reliability (Peterka, 2002; Polastri et al., 2012). Several studies suggest that older adults tend to rely more on vision compared to other senses, possibly compensating for age-related deterioration in other sensory modalities (Eikema et al., 2012; Haibach et al., 2009; Sundermier et al., 1996). We therefore hypothesized that removing visual information would disproportionately impair gravity-related motor optimization in older individuals. However, our findings did not support this hypothesis; there was no significant difference in performance between light and dark conditions. One possible explanation is that gravity-related motor optimization relies predominantly on anticipatory rather than online feedback control. Aging may alter the balance between these mechanisms rather than degrading them uniformly. In particular, reduced sensory reliability with age has been associated with greater weighting of internal sensorimotor predictions (Parthasharathy et al., 2022; Wolpe et al., 2016), while recent evidence indicates that anticipatory feedforward control of arm movements can remain preserved despite age-related deterioration of later feedback-dependent corrections (Matthijs et al., 2025). Consistent with this view, gravity-related motor planning itself also appears to remain largely preserved in healthy older adults (Poirier, Papaxanthis, Mathieu, et al., 2026). Such preservation of predictive control could allow older adults to maintain efficient gravity-related motor plans even when visual information is unavailable. This interpretation may be particularly relevant to the present fast arm movements, for which gravity-related optimization is largely established before movement onset and leaves relatively limited opportunity for online visual corrections. However, because our paradigm was not designed to dissociate feedforward and feedback contributions directly, this explanation remains to be tested experimentally.

### Perceptual performance and gravity-related motor optimization

One might speculate that participants with better gravity perception (as measured by verticality perception) would be more capable of leveraging it to optimize motor control in the gravity environment. Previous research has explored the links between perceptual abilities and motor skills, including gait disorders (Riskowski et al., 2005; Shao et al., 2022; Tan et al., 2011). Riskowski et al. (2005) showed that impaired proprioception was associated with a higher rate of loading during gait. Shao et al. (2022) found that reduced ankle proprioception in older adults was strongly correlated with an increased fear of falling. Tan et al. (2011) revealed that individuals with Parkinson’s disease who experience freezing of gait exhibit significant proprioceptive deficits when sensory inputs are altered, further impairing motor control. Together, these findings underscore the importance of proprioception in motor function. However, this was not observed in our study, as no link between optimization and proprioceptive performance was detected.

Previous literature does not reveal a strong link between perception and arm movement control. For instance, Kitchen & Miall (2019) and Helsen et al. (2016) did not observe an association between precision and proprioception during reaching tasks. In another study, Kitchen & Miall (2021) also investigated potential links between adaptation and proprioception, again finding none. Specifically regarding adaptation tasks, Vandevoorde & Orban De Xivry (2021) measured association between implicit adaptation and proprioceptive capacities and found no significant link. This apparent independence may be explained by the type of movement control involved in the present motor task, which has been shown to be primarily proactive (Gaveau & Papaxanthis, 2011; Gaveau et al., 2016; for a review see White et al., 2020), thus making it more dependent on gravity internal representation than on sensory feedback.

The lack of a association between perceptual abilities and movement optimization may come from the body’s ability to compensate for sensory deficits. It is well-documented that sensory systems often decline with age (Kenshalo, 1986; Saftari & Kwon, 2018; Swenor & Ehrlich, 2021; Zalewski, 2015), yet the brain adapts by integrating remaining sensory inputs more effectively to maintain functional motor control (Diederich et al., 2008; Murray & Wallace, 2012). This capacity, known as sensory compensation, suggests that when one sense deteriorates, others may become more pronounced or more heavily relied upon (used mainly for vision loss, Pieniak et al., 2022; Thompson Simon, 2015). For example, if proprioceptive feedback diminishes, the visual system might play a more significant role in guiding movement. This adaptive strategy could explain why older adults in our study were still able to optimize their movements despite showing declines in gravity perception. Their motor systems may have adapted by enhancing reliance on intact sensory modalities or by utilizing a more efficient motor control strategy that requires less precise sensory input. This compensatory mechanism could also mask potential links between specific sensory deficits and motor optimization, making them harder to detect in a study with limited statistical power. Future research should further explore how different sensory modalities contribute to motor optimization in aging populations, perhaps by manipulating sensory inputs more rigorously or by studying populations with varying degrees of sensory loss.

### Limits of Verticality-Based Gravity Measures

An important limitation is that gravity perception was inferred from verticality judgments. These tasks primarily assess the perceived direction of the gravitational vertical—or, in the arm-horizontal task, an orientation defined orthogonally to it—rather than the complete internal representation of gravity that may guide movement, which may also incorporate its magnitude and expected mechanical effects on the body (Lacquaniti et al., 2013; White et al., 2020). Moreover, subjective visual and haptic vertical tasks do not necessarily access a single, unitary gravity estimate: they weight visual, vestibular, and somatosensory information differently and may reflect partly distinct head- and body-centered representations (Fraser et al., 2015). Accordingly, the weak associations observed here should not be interpreted as evidence that graviceptive information in general is unrelated to motor optimization, because motor planning may depend on components of the internal gravity model that were not captured by our measures. Nevertheless, verticality tasks are established probes of the directional component of gravity estimation. Gravity estimation has been defined as estimating the direction of the gravitational vector, and subjective vertical judgments arise from the integration of otolithic, visual, and somatosensory signals (Barra et al., 2010; Dakin & Rosenberg, 2018; Tarnutzer et al., 2009). Estimates of verticality and self-orientation may therefore provide important contextual information for constructing gravity-centered representations before movement onset (White et al., 2020). Thus, the visual, haptic, and arm-based measures used here likely captured an important, albeit incomplete, component of gravity perception. Future studies should complement these assessments with paradigms that directly probe the perceived magnitude or mechanical consequences of gravity, or experimentally manipulate gravity-related torques, to determine which components of graviception are most closely associated with motor optimization.

### Conclusion

This study provides new insights into the dissociation between perceptual and motor changes in healthy aging. Despite age-related declines in some aspects of verticality perception, older adults continued to optimize their movements effectively, particularly by exploiting gravity to minimize muscular effort during arm movements. More broadly, these findings add to growing evidence that sensorimotor aging is not characterized by a uniform decline across functions, with some perceptual, proprioceptive, and motor processes remaining relatively preserved while others deteriorate (Saenen et al., 2023; Van De Plas & Orban de Xivry, 2026). Better characterizing these differential trajectories should help clarify the respective contributions of maintenance, reserve, and compensatory mechanisms to successful aging (Cabeza et al., 2018). More specifically, the present results reinforce recent evidence that anticipatory and predictive components of motor control are particularly resilient to healthy aging (Matthijs et al., 2025; Poirier, Papaxanthis, Mathieu, et al., 2026; Wolpe et al., 2016). Importantly, this preservation may not extend to pathological aging, as cognitive impairment has been associated with disruption of gravity-related motor planning (Poirier, Papaxanthis, Lordon, et al., 2026). Preserved anticipatory control may therefore represent a useful resource to exploit when developing strategies aimed at maintaining motor function and autonomy across the lifespan.

## Supporting information

Sypplementary Table 1

## Acknowledgements

We thank all the participants who took part in the experiment.

## Data, scripts, code, and supplementary information availability

The data and analysis scripts supporting the findings of this study will be made publicly available upon publication of the peer-reviewed article. Until then, they are available from the corresponding author upon reasonable request. Supplementary information is available alongside this manuscript on bioRxiv.

