## Supplementary material for "Age-related decline in gravity perception does not impair movement optimization": Sypplementary Table 1

**Supplementary Table 1. Associations between perceptual abilities and motor outcomes.** Results of the 12 linear mixed-effects models examining the associations between visual and body-related perceptual indices (bias and variability) and motor outcomes (ΔRDPV, Negativity Index, and movement duration). Age group, illumination condition, and the corresponding perceptual index were included as fixed effects, with participant as a random intercept. B: unstandardized regression coefficient; SE: standard error; df: Satterthwaite degrees of freedom; t: t-statistic; CI: unadjusted confidence interval. Holm–Bonferroni corrections were applied separately to the 12 tests associated with each family of predictors (age group, illumination condition, and perceptual indices). Intercept p-values were not corrected. Significant uncorrected p-values for the non-intercept fixed effects are indicated in bold.

**Models including visual perceptual indices comprised 59 participants and 116 observations, whereas models including body-related perceptual indices comprised 60 participants and 118 observations.**

**Pages 2 and 3 present the statistical outputs of the models using visual perceptual indices (bias and variability). Pages 4 and 5 present the statistical outputs of the models using body-related perceptual indices (bias and variability).**

| **ΔRDPV** |  | |  | | | Fixed Effects | | |  | |  | |
| --- | --- | --- | --- | --- | --- | --- | --- | --- | --- | --- | --- | --- |
|  | B | SE | | df | t | | *p* | Holm-adjusted *p* | | Lower 95% CI | | Upper 95% CI |
| *Intercept* | *0.021* | *0.003* | | *55.83* | *6.614* | | *1.520×10-8* | *-* | | *0.014* | | *0.027* |
| Illumination (light or dark) | -0.003 | 0.001 | | 56.50 | -1.843 | | 7.062×10-2 | 0.765 | | -0.005 | | 0.000 |
| Age group | -0.003 | 0.004 | | 55.79 | -0.705 | | 4.836×10-1 | 1.000 | | -0.010 | | 0.005 |
| Visual mean bias index | 0.004 | 0.004 | | 55.34 | 0.820 | | 4.159×10-1 | 1.000 | | -0.005 | | 0.013 |

| **ΔRDPV** |  | |  | | | Fixed Effects | | |  | |  | |
| --- | --- | --- | --- | --- | --- | --- | --- | --- | --- | --- | --- | --- |
|  | B | SE | | df | t | | *p* | Holm-adjusted *p* | | Lower 95% CI | | Upper 95% CI |
| *Intercept* | *0.021* | *0.003* | | *55.84* | *6.579* | | *1.735×10-8* | *-* | | *0.014* | | *0.027* |
| Illumination (light or dark) | -0.003 | 0.001 | | 56.50 | -1.843 | | 7.061×10-2 | 0.765 | | -0.005 | | 0.000 |
| Age group | -0.002 | 0.004 | | 55.88 | -0.574 | | 5.682×10-1 | 1.000 | | -0.010 | | 0.005 |
| Visual variability index | 0.003 | 0.005 | | 55.43 | 0.523 | | 6.033×10-1 | 1.000 | | -0.007 | | 0.013 |

| **NEGATIVITY INDEX** |  | |  | | | Fixed Effects | | |  | |  | |
| --- | --- | --- | --- | --- | --- | --- | --- | --- | --- | --- | --- | --- |
|  | B | SE | | df | t | | *p* | Holm-adjusted *p* | | Lower 95% CI | | Upper 95% CI |
| *Intercept* | *13.61* | *0.468* | | *56.37* | *29.09* | | *1.24×10-35* | *-* | | *12.669* | | *14.543* |
| Illumination (light or dark) | 0.238 | 0.195 | | 56.94 | 1.225 | | 2.258×10-1 | 1.000 | | -0.152 | | 0.628 |
| Age group | -0.124 | 0.541 | | 56.33 | -0.229 | | 8.196×10-1 | 1.000 | | -1.208 | | 0.960 |
| Visual mean bias index | -0.381 | 0.674 | | 55.94 | -0.565 | | 5.743×10-1 | 1.000 | | -1.731 | | 0.970 |

| **NEGATIVITY INDEX** |  | |  | | | Fixed Effects | | |  | |  | |
| --- | --- | --- | --- | --- | --- | --- | --- | --- | --- | --- | --- | --- |
|  | B | SE | | df | t | | *p* | Holm-adjusted *p* | | Lower 95% CI | | Upper 95% CI |
| *Intercept* | *13.61* | *0.469* | | *56.37* | *29.02* | | *1.38×10-35* | *-* | | *12.671* | | *14.550* |
| Illumination (light or dark) | 0.238 | 0.195 | | 56.93 | 1.223 | | 2.262×10-1 | 1.000 | | -0.152 | | 0.628 |
| Age group | -0.227 | 0.568 | | 56.41 | -0.399 | | 6.911×10-1 | 1.000 | | -1.366 | | 0.912 |
| Visual variability index | -0.118 | 0.747 | | 56.01 | -0.158 | | 8.752×10-1 | 1.000 | | -1.615 | | 1.379 |
| **MOVEMENT DURATION** |  | |  | | | Fixed Effects | | |  | |  | |
|  | B | SE | | df | t | | *p* | Holm-adjusted *p* | | Lower 95% CI | | Upper 95% CI |
| *Intercept* | *0.41* | *0.008* | | *56.02* | *51.48* | | *7.25×10-49* | *-* | | *0.391* | | *0.422* |
| Illumination (light or dark) | 0.000 | 0.002 | | 56.29 | 0.029 | | 9.772×10-1 | 1.000 | | -0.004 | | 0.004 |
| Age group | 0.012 | 0.009 | | 56.00 | 1.361 | | 1.788×10-1 | 1.000 | | -0.006 | | 0.031 |
| Visual mean bias index | -0.003 | 0.011 | | 55.79 | -0.273 | | 7.858×10-1 | 1.000 | | -0.026 | | 0.020 |

| **MOVEMENT DURATION** |  | |  | | | Fixed Effects | | |  | |  | |
| --- | --- | --- | --- | --- | --- | --- | --- | --- | --- | --- | --- | --- |
|  | B | SE | | df | t | | *p* | Holm-adjusted *p* | | Lower 95% CI | | Upper 95% CI |
| *Intercept* | *0.41* | *0.008* | | *56.03* | *51.59* | | *6.33×10-49* | *-* | | *0.391* | | *0.422* |
| Illumination (light or dark) | 0.000 | 0.002 | | 56.30 | 0.026 | | 9.790×10-1 | 1.000 | | -0.004 | | 0.004 |
| Age group | 0.008 | 0.010 | | 56.05 | 0.867 | | 3.894×10-1 | 1.000 | | -0.011 | | 0.027 |
| Visual variability index | 0.007 | 0.013 | | 55.84 | 0.536 | | 5.939×10-1 | 1.000 | | -0.018 | | 0.032 |

| **ΔRDPV** |  | |  | | | Fixed Effects | | |  | |  | |
| --- | --- | --- | --- | --- | --- | --- | --- | --- | --- | --- | --- | --- |
|  | B | SE | | df | t | | *p* | Holm-adjusted *p* | | Lower 95% CI | | Upper 95% CI |
| *Intercept* | *0.02* | *0.003* | | *56.88* | *6.25* | | *5.563×10-8* | *-* | | *0.013* | | *0.026* |
| Illumination (light or dark) | -0.003 | 0.001 | | 57.51 | -1.887 | | 6.420×10-2 | 0.765 | | -0.005 | | 0.000 |
| Age group | -0.002 | 0.003 | | 56.89 | -0.564 | | 5.752×10-1 | 1.000 | | -0.008 | | 0.005 |
| Body-related bias index | 0.000 | 0.004 | | 56.38 | -0.001 | | 9.989×10-1 | 1.000 | | -0.009 | | 0.009 |

| **ΔRDPV** |  | |  | | | Fixed Effects | | |  | |  | |
| --- | --- | --- | --- | --- | --- | --- | --- | --- | --- | --- | --- | --- |
|  | B | SE | | df | t | | *p* | Holm-adjusted *p* | | Lower 95% CI | | Upper 95% CI |
| *Intercept* | *0.02* | *0.003* | | *56.95* | *6.40* | | *3.130×10-8* | *-* | | *0.014* | | *0.026* |
| Illumination (light or dark) | -0.003 | 0.001 | | 57.61 | -1.890 | | 6.378×10-2 | 0.765 | | -0.005 | | 0.000 |
| Age group | 0.000 | 0.003 | | 56.61 | -0.025 | | 9.805×10-1 | 1.000 | | -0.007 | | 0.007 |
| Body-related SD index | -0.005 | 0.004 | | 56.87 | -1.276 | | 2.071×10-1 | 1.000 | | -0.013 | | 0.003 |

| **NEGATIVITY INDEX** |  | |  | | | Fixed Effects | | |  | |  | |
| --- | --- | --- | --- | --- | --- | --- | --- | --- | --- | --- | --- | --- |
|  | B | SE | | df | t | | *p* | Holm-adjusted *p* | | Lower 95% CI | | Upper 95% CI |
| *Intercept* | *13.56* | *0.438* | | *57.36* | *30.96* | | *1.72×10-37* | *-* | | *12.686* | | *14.440* |
| Illumination (light or dark) | 0.227 | 0.192 | | 57.97 | 1.183 | | 2.416×10-1 | 1.000 | | -0.157 | | 0.610 |
| Age group | -0.436 | 0.441 | | 57.37 | -0.989 | | 3.267×10-1 | 1.000 | | -1.319 | | 0.447 |
| **Body-related bias index** | **1.532** | **0.607** | | **56.87** | **2.523** | | **1.447×10-2** | **0.174** | | **0.316** | | **2.749** |

| **NEGATIVITY INDEX** |  | |  | | | Fixed Effects | | |  | |  | |
| --- | --- | --- | --- | --- | --- | --- | --- | --- | --- | --- | --- | --- |
|  | B | SE | | df | t | | *p* | Holm-adjusted *p* | | Lower 95% CI | | Upper 95% CI |
| *Intercept* | *13.58* | *0.463* | | *57.36* | *29.35* | | *3.05×10-36* | *-* | | *12.653* | | *14.506* |
| Illumination (light or dark) | 0.227 | 0.192 | | 57.93 | 1.183 | | 2.415×10-1 | 1.000 | | -0.157 | | 0.611 |
| Age group | -0.317 | 0.503 | | 57.05 | -0.630 | | 5.313×10-1 | 1.000 | | -1.323 | | 0.690 |
| Body-related SD index | 0.027 | 0.599 | | 57.28 | 0.046 | | 9.636×10-1 | 1.000 | | -1.171 | | 1.226 |

| **MOVEMENT DURATION** |  | |  | | | Fixed Effects | | |  | |  | |
| --- | --- | --- | --- | --- | --- | --- | --- | --- | --- | --- | --- | --- |
|  | B | SE | | df | t | | *p* | Holm-adjusted *p* | | Lower 95% CI | | Upper 95% CI |
| *Intercept* | *0.41* | *0.008* | | *57.02* | *52.85* | | *3.90×10-50* | *-* | | *0.391* | | *0.422* |
| Illumination (light or dark) | 0.000 | 0.002 | | 57.29 | -0.015 | | 9.885×10-1 | 1.000 | | -0.004 | | 0.004 |
| Age group | 0.012 | 0.008 | | 57.02 | 1.570 | | 1.219×10-1 | 1.000 | | -0.003 | | 0.028 |
| Body-related bias index | -0.011 | 0.011 | | 56.77 | -1.018 | | 3.129×10-1 | 1.000 | | -0.032 | | 0.011 |

| **MOVEMENT DURATION** |  | |  | | | Fixed Effects | | |  | |  | |
| --- | --- | --- | --- | --- | --- | --- | --- | --- | --- | --- | --- | --- |
|  | B | SE | | df | t | | *p* | Holm-adjusted *p* | | Lower 95% CI | | Upper 95% CI |
| *Intercept* | *0.41* | *0.008* | | *57.01* | *52.40* | | *6.39×10-50* | *-* | | *0.391* | | *0.422* |
| Illumination (light or dark) | 0.000 | 0.002 | | 57.29 | -0.017 | | 9.869×10-1 | 1.000 | | -0.004 | | 0.004 |
| Age group | 0.013 | 0.008 | | 56.85 | 1.508 | | 1.372×10-1 | 1.000 | | -0.004 | | 0.030 |
| Body-related SD index | -0.004 | 0.010 | | 56.97 | -0.439 | | 6.622×10-1 | 1.000 | | -0.025 | | 0.016 |
